# *TimeTree 6*: a growing timetree of life reveals evolutionary patterns and processes

**DOI:** 10.64898/2026.12.13.773679

**Authors:** S. Blair Hedges, Jack M. Craig, Michael Suleski, Kelly Abramowitz, John Allard, Ava Beasley, Allan S. Thomas, Sudhir Kumar

## Abstract

The *TimeTree* project synthesizes species divergence times from published molecular and genomic studies and presents them in a searchable timetree of life online (https://timetree.org). It makes both original data and evolutionary syntheses available to researchers and the public. Now, *TimeTree 6* contains published divergence times from 5,072 studies and 208,732 species, expanding species coverage by 52% over the previous version. The new release introduces improved methods for adding and synthesizing published timetrees, displays lineages-through-time, and presents metrics of phylogenetic diversity, evolutionary distinctiveness, and pendant-edge length. Consensus divergence times showed little or no directional change across five publication intervals spanning 2000–2025, despite continuous methodological and data advancements. We used the newly assembled global timetree to reassess general evolutionary patterns previously detected in *TimeTree* with fewer species. Our new analyses confirm that species diversity is expanding at a relatively constant rate overall and within smaller groups, followed by a terminal rate increase associated with insufficient sequence sampling. Notably, the time-to-speciation (1–4 million years) remains surprisingly similar across eukaryotes, questioning reported examples of rapid speciation occurring in much smaller time spans. In contrast, ages of Linnaean taxonomic ranks above species, which are not natural, are highly inconsistent in origin dates across groups, limiting rank-based comparisons. *TimeTree 6* therefore provides both an expanded public resource for evolutionary timescales and a framework for investigating large-scale patterns across the tree of life. Data can be downloaded from the *TimeTree* website or retrieved through its application programming interface.

## Introduction

Until the mid-20th century, our knowledge of the timetree of life (TTOL) came exclusively from the fossil record. Then, in the early 1960s, comparison of some of the first protein sequences in different species spawned the idea of a molecular evolutionary clock (Zuckerkandl and Pauling 1962; Zuckerkandl and Pauling 1965). In only a few short years, evolutionary hypotheses based on the fossil record were being challenged by evidence from molecular clocks and timetrees (Sarich and Wilson 1967). Since then, thousands of molecular timetree studies have been published, creating a demand for a way to store, synthesize, and retrieve such complex data (Hedges and Kumar 2009).

The *TimeTree* project began filling that void in the early 2000s, with the development of a computational tool that used the evolutionary hierarchy to capture greater information than was contained in divergence times reported in individual studies or their sum (Hedges, et al. 2006). The resulting database was made available online for use by scientists and the public (https://timetree.org). Successive advances involved expanding the number of studies curated, resource accessibility on smartphones, new approaches to assemble large numbers of timetrees encompassing tens of thousands of species, and the ability to serve timetrees of user-specified clades, timelines of any species, and visualizations of events in Earth and environmental history (Kumar and Hedges 2011; Hedges, et al. 2015; Kumar, et al. 2017; Kumar, et al. 2022). The most recent version (*TimeTree 5)* also added an application programming interface (API) for researchers, with both source and synthesized timetrees (Kumar, et al. 2022). Overall impact has been high, with 521,019 database searches during 2025 and 294,894 during the first six months of 2026, and 10,285 total citations to *TimeTree* and its associated book (*supplementary table S1*).

Here, we present Version 6 of *TimeTree*, which includes an expanded set of studies and species, refinement to the synthesis of source-tree topologies and divergence times, and new displays of metrics useful for researchers in the fields of ecology, evolution, and biodiversity. We first describe the expanded resource, its improved analytical framework, and new options for interactive and programmatic access. We then use the much larger TTOL to ask whether divergence time estimates have changed directionally during the last 25 years and to revisit three patterns previously examined with a smaller dataset: temporal inconsistency among Linnaean ranks, reconstructed branching rates through time, and the time required for speciation (Hedges, et al. 2015).

## RESULTS and DISCUSSION

### TimeTree 6 and its expanded coverage

The *TimeTree* resource is a modular, multi-tiered web application that synthesizes primary data (timetrees) from thousands of articles and other publicly available sources. It collects and manages scientific knowledge, translates it into consistently formatted data, generates a global synthesis, and facilitates interactive exploration and visualization (Hedges, et al. 2006; Kumar, et al. 2022). It uses an evolutionary hierarchy (TTOL) to capture greater information than is contained in individual studies or their sum (Hedges, et al. 2006). As a result, studies that do not contain queried taxa may contribute to the time estimate for a node in the TTOL, in addition to those studies that do contain those queried taxa (Hedges, et al. 2006).

After two decades, the sixth edition of *TimeTree* (*TimeTree 6*) contains divergence time information from 5,072 individual studies representing 208,732 species, approximately 52% more species than *TimeTree 5,* released in 2022 (**Fig. 1**; *Materials and methods*). The species in *TimeTree 6* represent ∼8% of the 2.5 million known (described) species of life, still indicating a low level of overall taxonomic completeness (**Fig. 2**). However, species-level completeness among vertebrate animals is quite high (53%), with amphibians (71%), mammals (73%), and birds (67%) being among the most complete major groups (**Fig. 2**).

**Figure 1.**
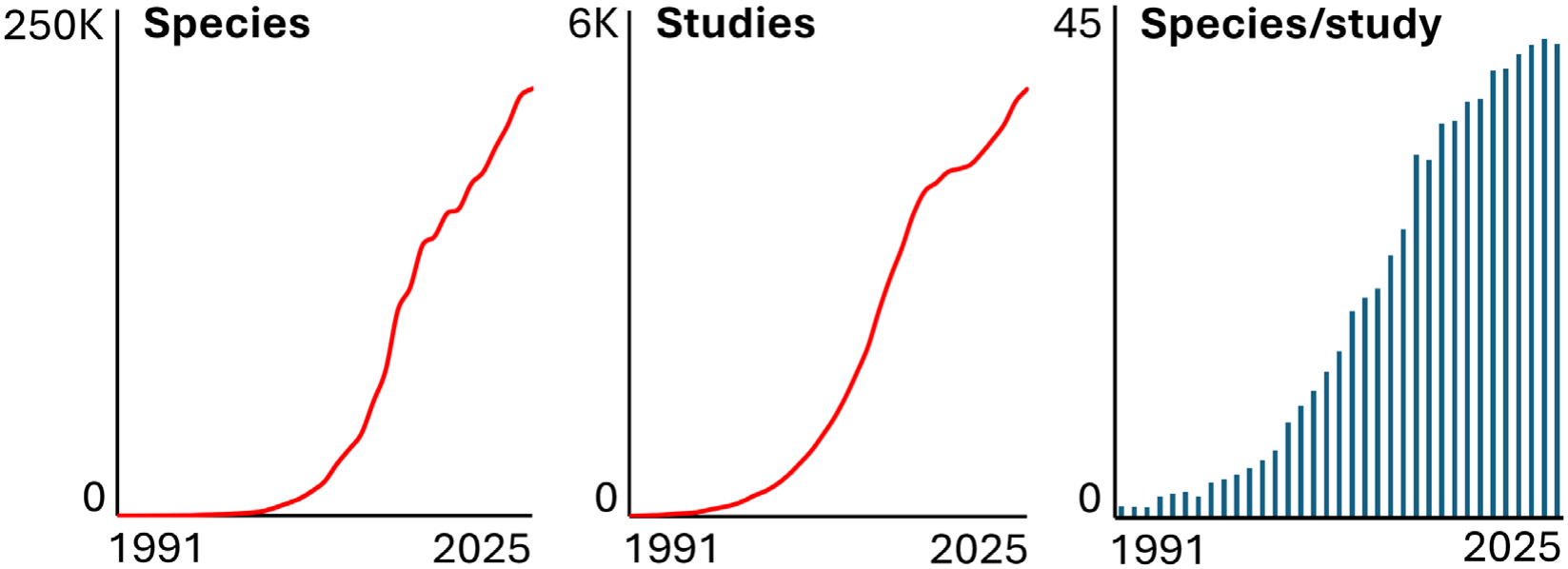
Growth of *TimeTree*. Data are plotted by study year showing cumulative number of species, cumulative number of studies (research publications), and number of species per study.

**Figure 2.**
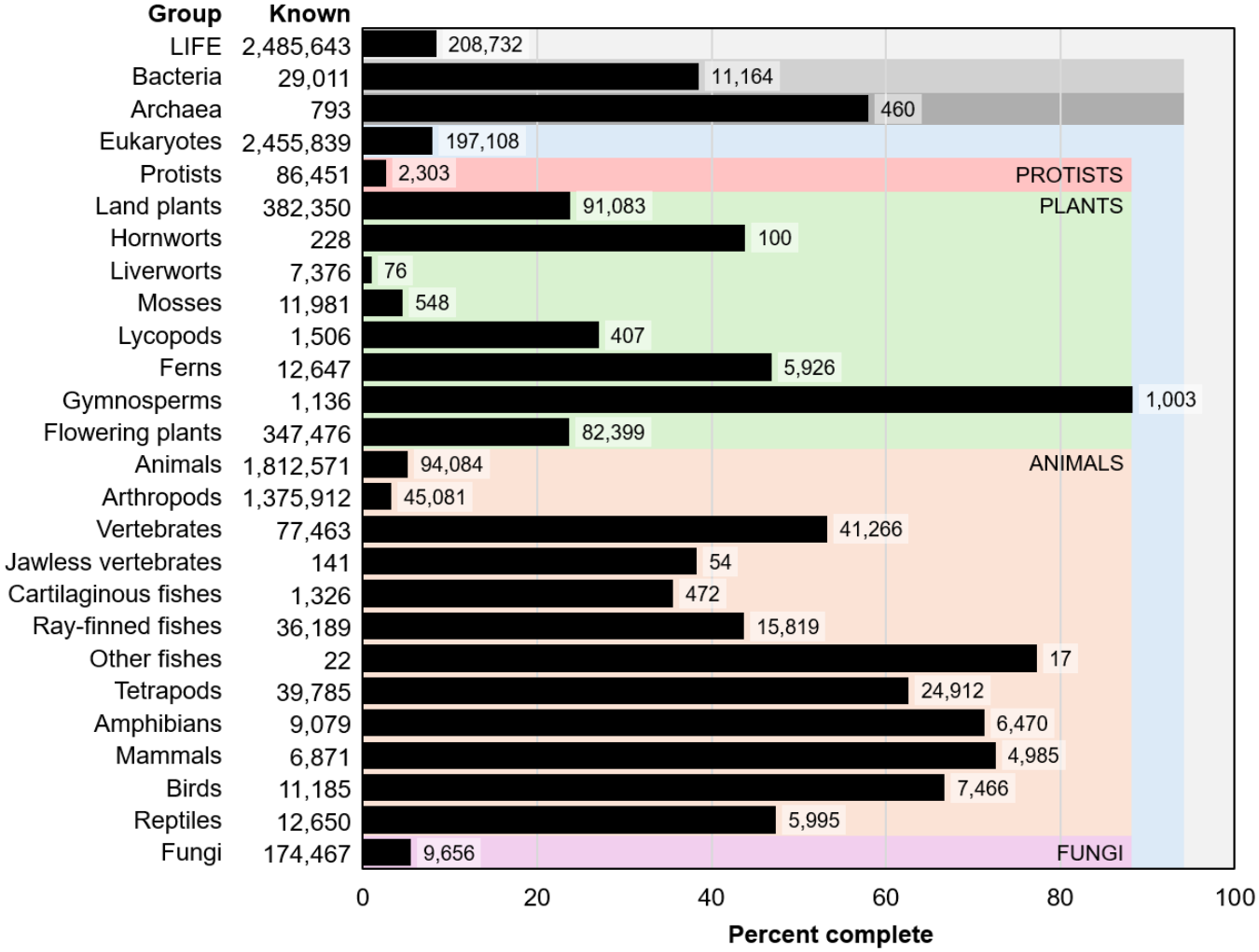
Known species of organisms and their corresponding representation in *TimeTree 6*. The database sources, all accessed in July, 2026, are: *LPSN* (Parte, et al. 2020) for Bacteria and Archaea; *Catalogue of Life* (Bánki, et al. 2026) for protists (all eukaryotes excluding plants, animals, and fungi), animals, arthropods, and fungi; *World Flora Online* (Borsch, et al. 2020) for hornworts, liverworts, mosses, lycopods, gymnosperms, and flowering plants; *Eschmeyer’s Catalog of Fishes* (Fricke, et al. 2026) for jawless vertebrates, cartilaginous fishes, ray-finned fishes, and other fishes (bichirs, coelacanths, and lungfish); *Amphibiaweb* (Amphibiaweb 2026) for amphibians; *Mammal Diversity Database* (Mammal Diversity Database 2026) for mammals; *Datazone* (Birdlife International 2026) for birds; and *Reptile Database* (Uetz, et al. 2026) for reptiles. This list was used to assemble numbers for life, eukaryotes, tetrapods, and vertebrates. Commonly recognized paraphyletic groups (reptiles, protists) are used here for practicality.

Notably, *TimeTree 6* is based on an order of magnitude more timetree studies (5,072 versus 173) than used in the latest edition of the *OpenTree* taxonomy (McTavish, et al. 2015; Rees and Cranston 2017) and its dependents (Sanchez Reyes, et al. 2024). Timing the *OpenTree* topology resulted in a maximum of molecular-derived dates for 77,492 nodes in the 2.3-million-tip topology (Duke, et al. 2026), as compared to *TimeTree* with 208,739 nodes where at least one study contributed to a molecular date.

In the timed OpenTree topology, the remaining dates with no associated published study are imputed using a BLADJ-based interpolation algorithm. *TimeTree* Version 3 (Hedges, et al. 2015) is the largest contributor of entirely data-based divergence times in the *OpenTree* topology, while other studies contributing many nodes rely on imputed dates. Compared with *TimeTree*, *OpenTree*’s effort is different as it updates a taxonomy-based scaffold using preferred timed and untimed phylogenies that have been pruned, remapped, and modified to conform to the synthetic scaffold. In contrast, *TimeTree* is the only resource that systematically harvests, curates, harmonizes, and preserves published molecular timetrees, which are then synthesized into a global timetree.

Species enter *TimeTree* through published studies. Although 5,072 published studies are included in *TimeTree 6*, an unknown fraction of relevant studies remains uncaptured. Some timetrees are hidden in studies that do not contain common search terms. As search methods improve (Stanojevic, et al. 2023), these missing studies can be found and added to *TimeTree*. Furthermore, some species have sequences in NCBI (Schoch, et al. 2020) but have never been included in a time-estimation study. For example, there are twice as many species in NCBI as there are in *TimeTree 6*. Of the NCBI species not in *TimeTree*, there are three major explanations: they may be associated with a study not yet captured by *TimeTree*, they are unable to be timed because the sequences are not alignable with available sequences (e.g., they are different genes), or they can be timed but no study has yet done so. Recently, studies have shown success in expanding taxonomic completeness using that third fraction of NCBI species missing from *TimeTree* (Craig, et al. 2023; Craig, et al. 2024; Craig, et al. 2025).

### Advances in synthesis and divergence time estimation

The TTOL (Fig. 3) assembles divergence times and timetrees from the corpus of published studies into a cohesive database hierarchy, which is required for its function. The new version introduces refinements that increase concordance between the assembled TTOL and published source trees. Conflicting portions of the conservative taxonomic backbone (initialized using the NCBI taxonomy) are relaxed only when multiple independent source trees are mutually concordant in contradicting the backbone. Clades are first resolved to maximize compatibility with relevant source subtrees, after which incompletely resolved regions are passed to a modified hierarchical average linkage procedure (see *Materials and methods*). Local resolutions are then tested and iteratively rearranged to maximize concordance with the topologies most strongly supported by source trees. Interpolated and smoothed node times are now identified explicitly on the *TimeTree* website.

**Figure 3.**
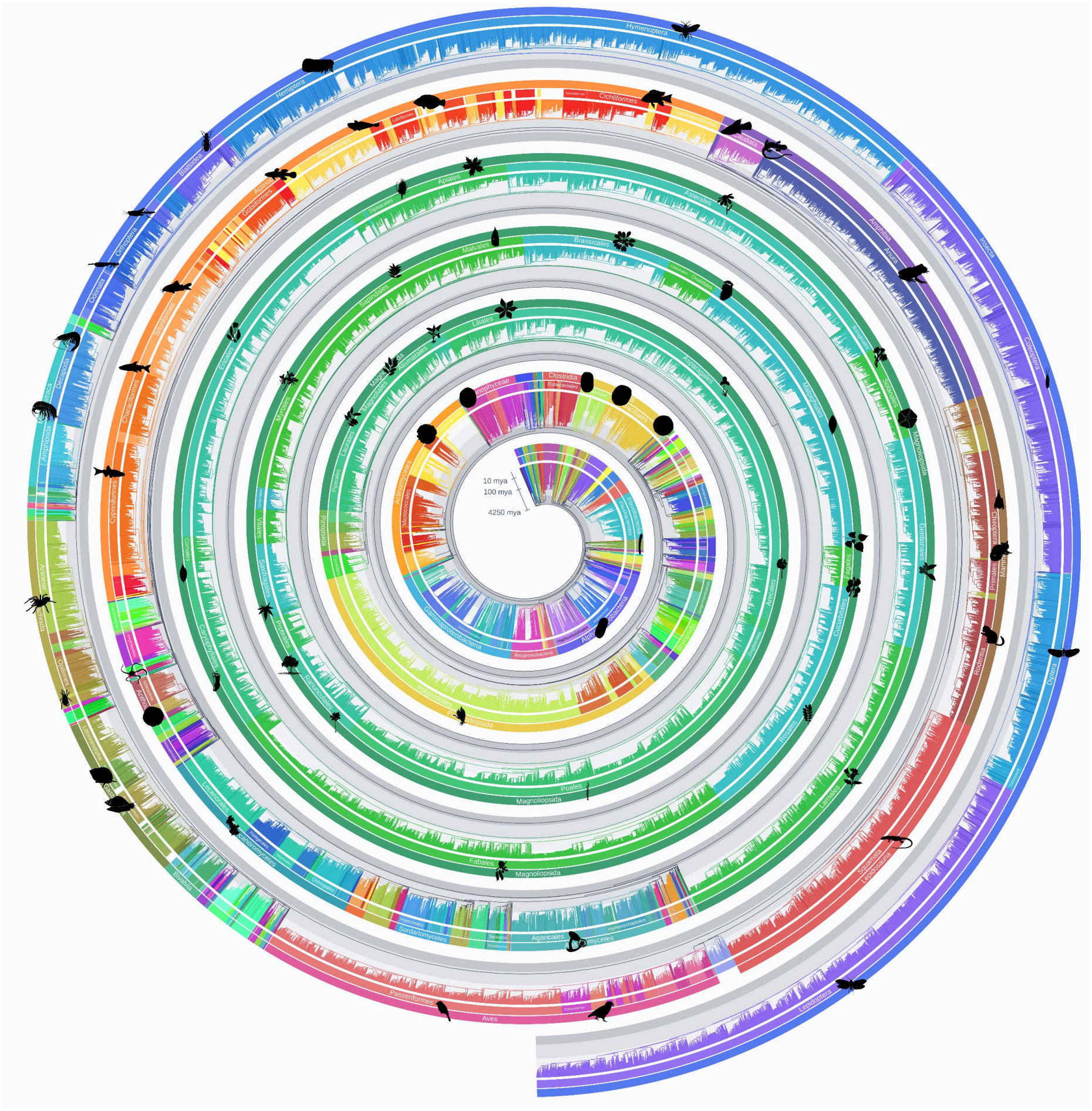
A timetree of 208,732 species synthesized from times of divergence published in 5,072 studies. Evolutionary history is compressed into a narrow strip and then arranged in a spiral with one end in the middle and the other on the outside using the Big Tree Viewer software (https://bigtreeviewer.net/). Therefore, time progresses across the width of the strip at all places, rather than along the spiral. Time is shown in billions of years on a log scale and indicated throughout by bands of gray. Major taxonomic groups are labeled, and the different color ranges correspond to the main taxonomic divisions of this tree.

*TimeTree 6* also replaces the median used in earlier releases with the Huber M-estimator (Huber 1964, 1967) for synthesizing published estimates of the same divergence. Published estimates can differ due to differences in molecular datasets, calibration strategies, clock models, and taxon sampling, and studies may share some of these inputs. The Huber estimator retains quantitative contributions from all curated estimates while limiting the influence of highly discordant values. Confidence intervals or minimum-maximum ranges, as appropriate, summarize uncertainty in the literature-consensus estimates. However, such uncertainty estimates do not account for dependence among studies due to the use of overlaps in the sequence data analyzed.

### New web tools and programmatic access

Users have three primary ways to access data on *TimeTree* (https://timetree.org/) (Kumar, et al. 2022). The most common query is the pairwise “Get Divergence Time” search, to find the average split time of any two taxa. A results tab appears with consensus divergence time and a measure of uncertainty (range or confidence interval) based on studies containing the pertinent divergence times. In addition, a list of studies pertaining to the divergence time and other related statistical and earth history information is shown (Kumar, et al. 2022). Secondly, a user may obtain a timeline showing evolutionary branching from the perspective of any selected species, extending back to the origin of life. Thirdly, users may obtain timetrees for named clades or a custom list of taxa and export the resulting timetrees.

*TimeTree 6* expands these outputs with metrics useful in ecology, evolution, and biodiversity research. Users can generate lineages-through-time graphs to visualize the accumulation of reconstructed lineages and obtain estimates of phylogenetic diversity, evolutionary distinctiveness, and pendant-edge length for selected taxa (**Fig. 4**). These functions allow a user to move directly from a retrieved timetree to commonly used measures of evolutionary history and taxon-specific isolation. The results and underlying trees can be downloaded for additional analysis.

**Figure 4.**
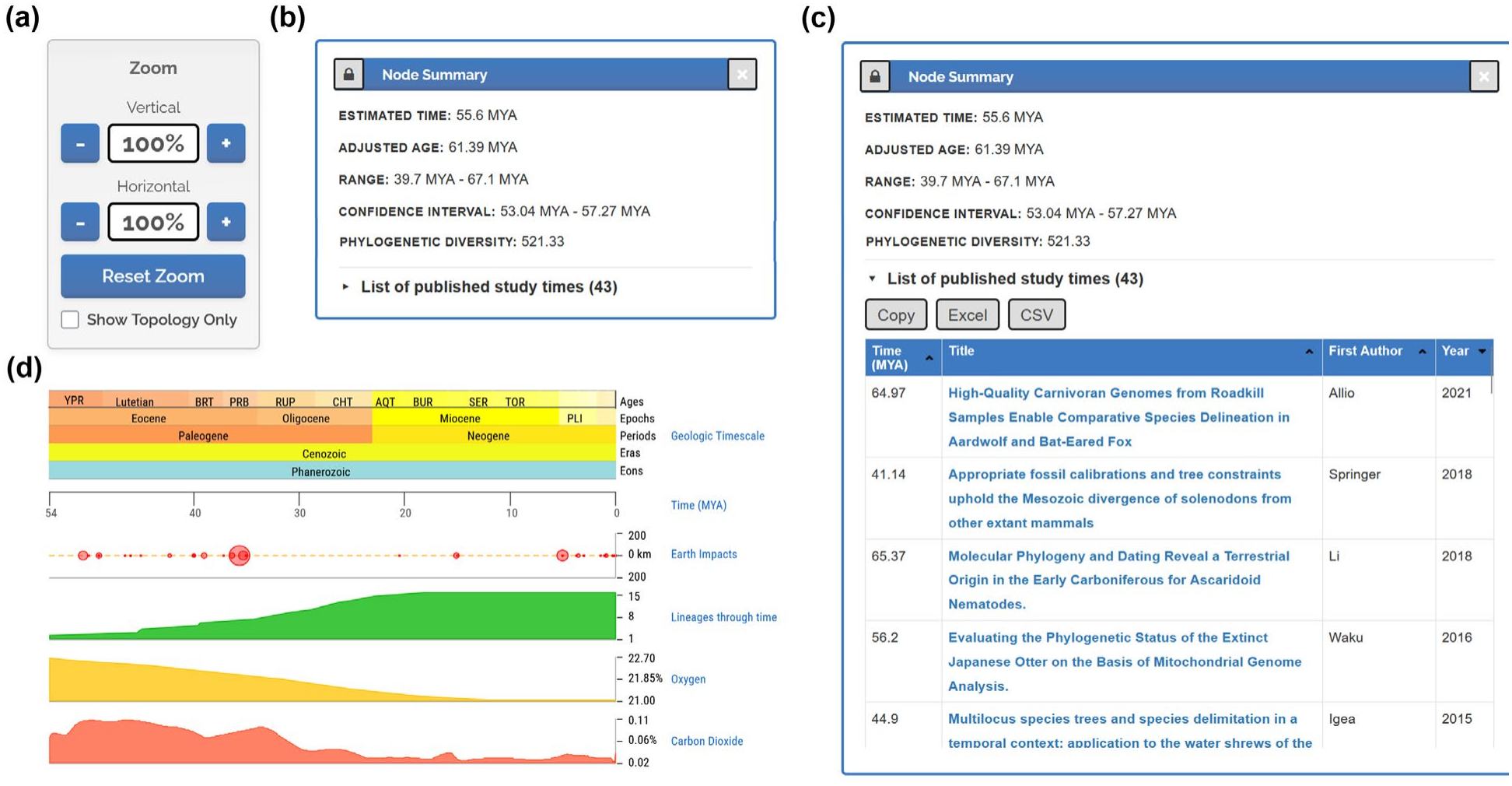
Examples of the *TimeTree 6* user interface. (a) The navigation panel including individual-axis zoom options and topology-only toggle. (b) The node tooltip with a tabbed interface highlights essential node information. The primary Node Summary tab displays estimated time, range, CI, and phylogenetic diversity. The Study Times tab displays a table of contributing studies, linking to individual study times and timetrees. For ease of navigation, this dialog can be freely moved or resized by the user and is visually locked in place as the user scrolls. The dialog retains the user’s preferences until it is closed. (c) The mobile interface for tree searches displays a variant of the study times table formatted for mobile screen proportions. (d) The additional display panel, including the new lineages-through-time plot.

In addition, the *TimeTree 6* graphical interface continues to show events in geological time and astronomical history, including Earth impacts, oxygen levels, and solar luminosity. Queries can also be made programmatically through the *TimeTree* API (http://timetree.temple.edu/api). Commands and examples are provided in the *TimeTree* site documentation, see also (Kumar, et al. 2022).

### Stability of divergence time estimates over 25 years

Because *TimeTree* includes studies published over decades using increasingly larger datasets and continuously improving methods, we asked whether estimates for the same nodes changed directionally through time. We focused on node ages in the TTOL among five non-cumulative 5-year intervals spanning 2000–2004, 2005–2009, 2010–2014, 2015–2019, and 2020–2025 (i.e., a single study time for a node was used in only one of the 5-year bins). The last interval included some studies from 2025 for completeness. We compared all possible nodes (623) meeting our criterion for inclusion whereby each retained node was represented in at least four of five intervals (i.e., having different studies bearing on the same TTOL node in 4 or 5 of the 5 binned intervals). To make temporal changes comparable among nodes with different ages, estimates were expressed (i.e., normalized) relative to the node-specific reference value (the Huber estimator displayed by *TimeTree*) used in the analysis.

Although node times shifted significantly over 25 years (Page’s L, p < 0.001), the shift was small (median about 1 percentage point per five-year interval; Kendall’s W = 0.03). It was concentrated around 2010 and was minor relative to the scatter among nodes within each interval. Variation among estimates, by contrast, decreased substantially, from SD 38% to 17–22%.

Therefore, consensus divergence time estimates were remarkably similar among publication intervals across the 25-year period (**Fig. 5**; *Materials and methods*; supplementary table S2). The decrease in dispersion and frequency of outliers in recent intervals possibly reflects the increasing use of large molecular datasets. Only eight of the nodes (0.06%) showed a consistent, monotonic, directional trend across all five intervals. Thus, despite major advances in molecular data and dating methods, the literature synthesis shows broad stability in divergence time estimates, accompanied by a modest improvement in precision.

**Figure 5.**
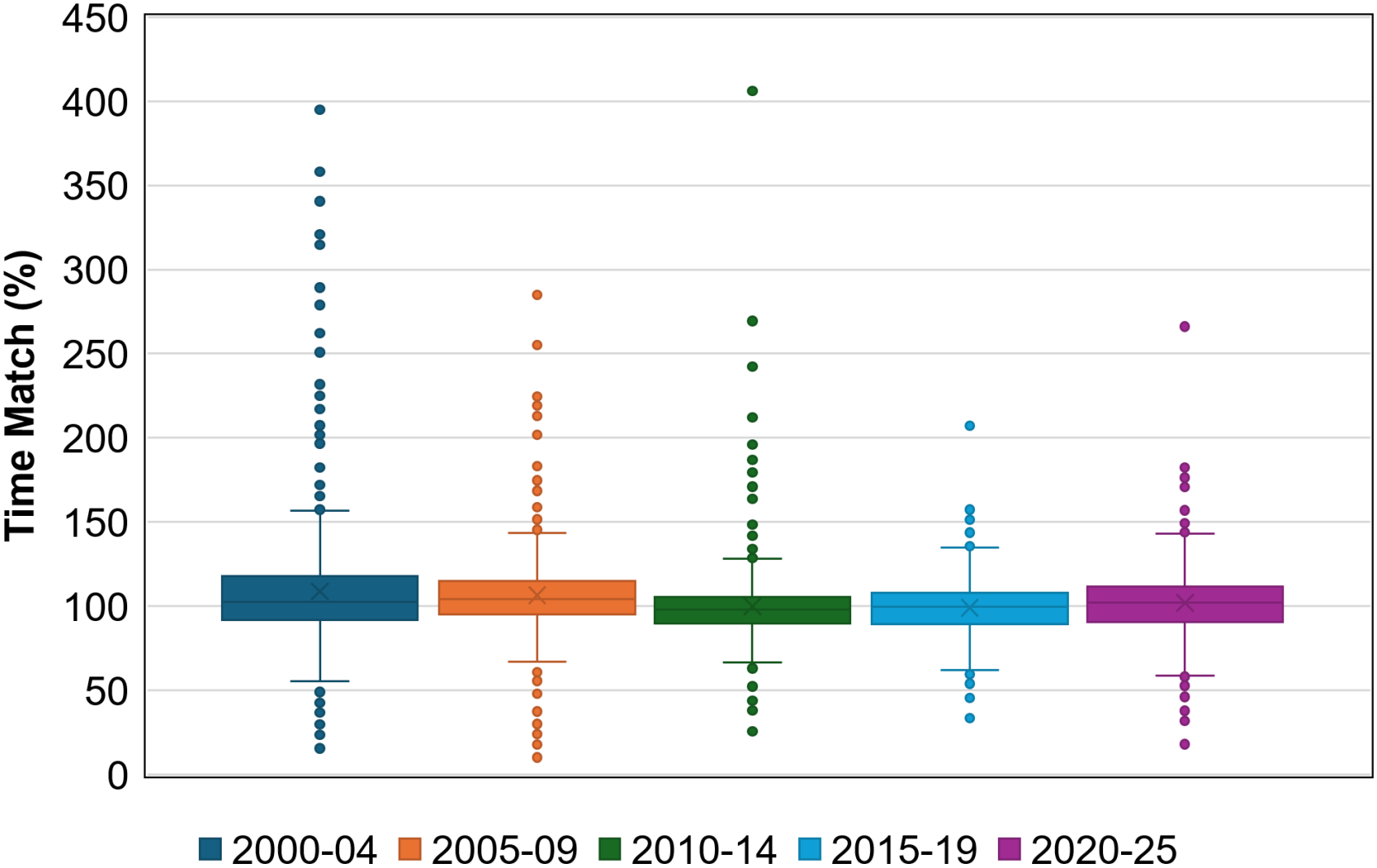
Progression of molecular time estimation over 25 years (2000–2025). Times of the 623 nodes compared were normalized to the percent of the node-specific reference value (Huber estimator) presented in *TimeTree* (Y-axis).

### Temporal inconsistency of Linnaean ranks

Comparing the crown time of different Linnaean groups, we found that they continue to show wide variation (**Fig. 6**; Materials and methods; supplementary table S3), as was revealed previously with only one-quarter of the current number of species (Hedges, et al. 2015). For example, a class (higher rank) of angiosperm averages younger than an order (lower rank) of fungus, and orders of squamate reptiles (∼220 Ma) are more than four times older than orders of birds (∼50 Ma).

**Figure 6.**
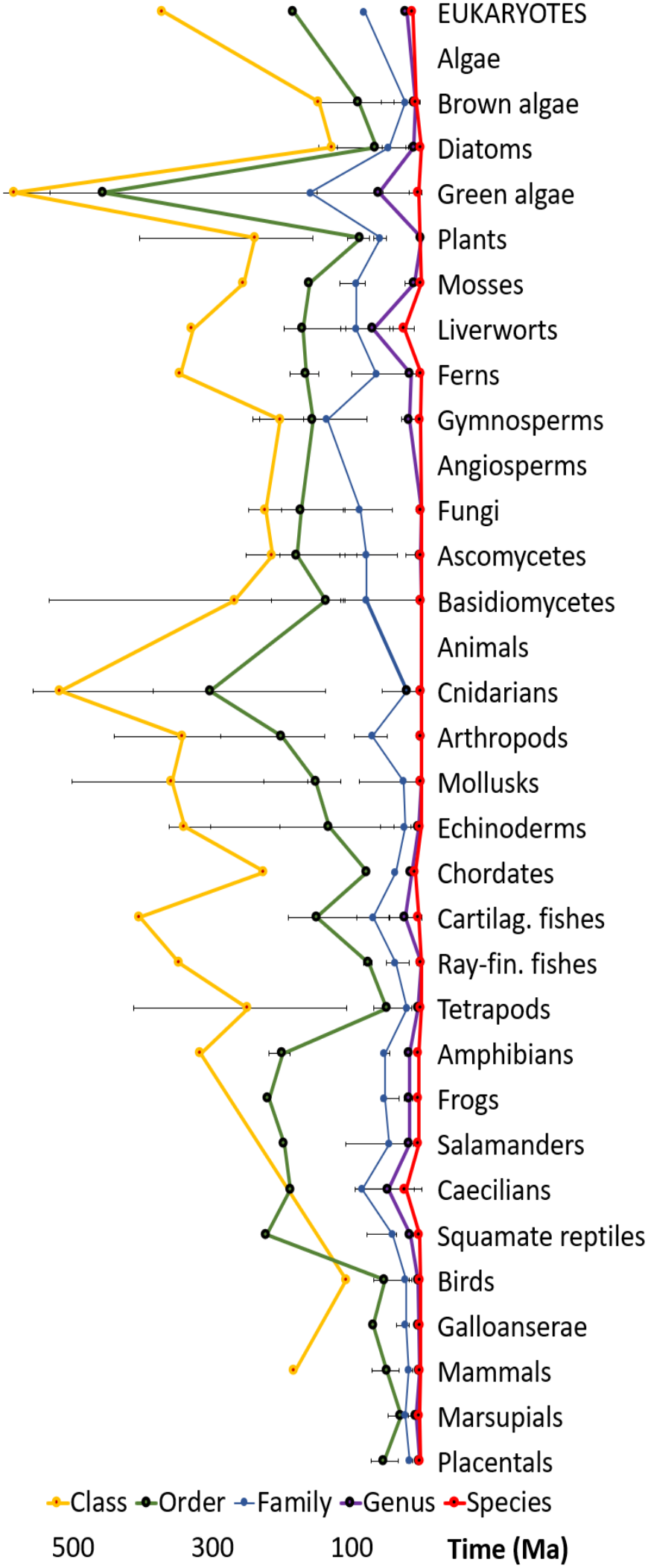
Inconsistency of Linnaean rank times in the TTOL. Time estimates of ranks above the species level show wide variation, limiting useful comparisons among groups. Stem time is shown for species and crown time for all others. Modes and CIs are indicated (see *Materials and Methods*, *Supplementary Material* online).

Some authors have made arguments for correcting this imbalance and developing a time-standardized framework for biological classification (Avise 2009; Avise and Liu 2011). Although that is an ideal goal, it is unlikely to happen soon because classification is conservative and highly integrated, such that a single change can lead to a cascade of other changes and cause “revision shock” (Hedges 2013). Nonetheless, time-standardization of taxonomy should be considered where feasible. Some studies make broad comparisons across groups at the same taxonomic rank (e.g., Mora, et al. 2011), but these data suggest that practice can be problematic.

### Diversification rate variation

The current diversity of life on Earth arose through a process of lineage splitting that began with a single ancestral lineage about four billion years ago. Analysis of this process in the TTOL (Fig. 7; Materials and methods) shows the same broad pattern found earlier (Hedges, et al. 2015): an approximately constant rate of diversification followed by a terminal rate increase (TRI). Focusing first on the region of constant rate, we repeated the analysis on unsmoothed data and obtained similar rate plots (Fig. 7j–r), indicating that smoothing was not responsible for the constant-rate pattern.

**Figure 7.**
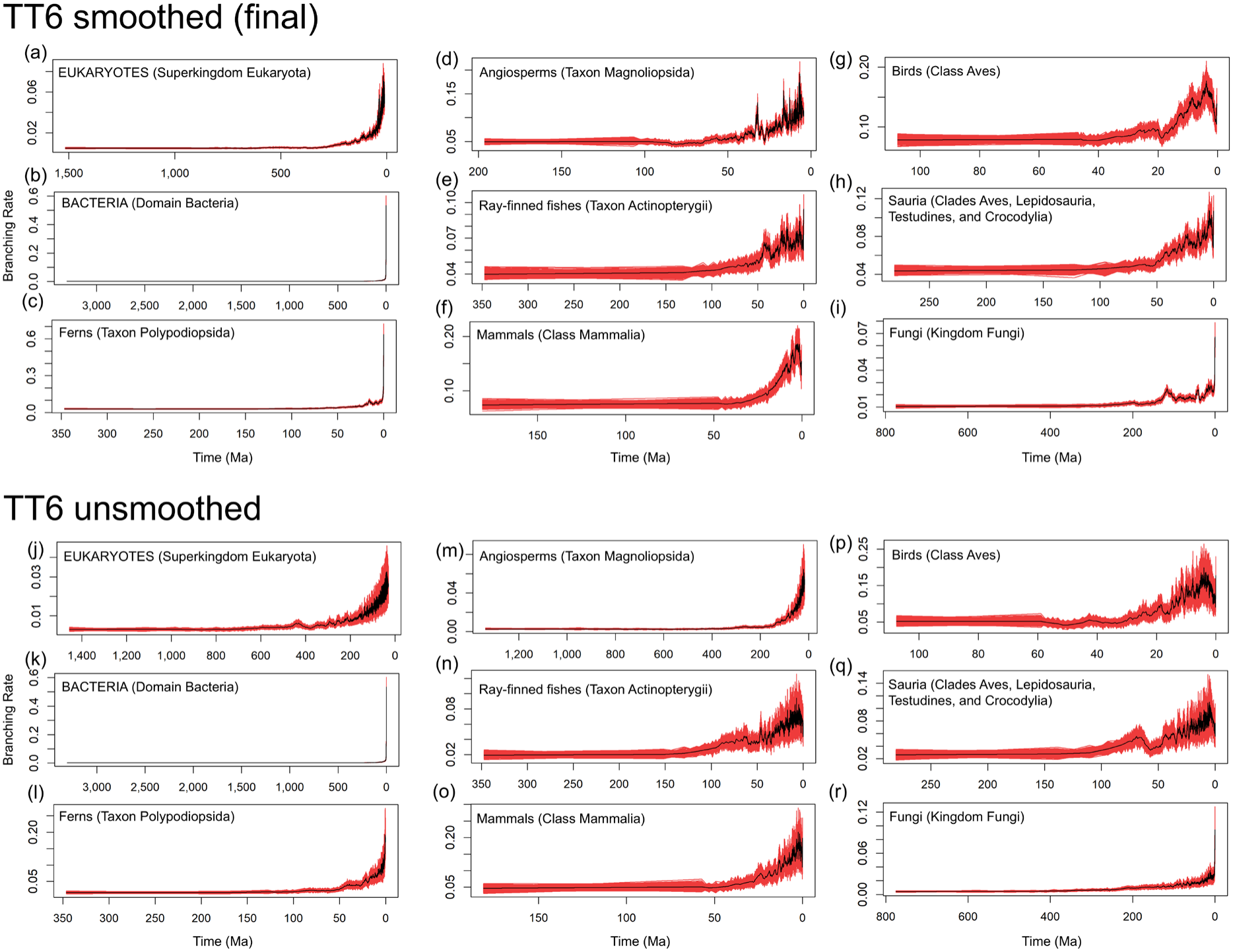
(a–i, smoothed TTOL; j–r, unsmoothed) Patterns of lineage diversification through time in eukaryotes (a, j), bacteria (b, k), and subclades of eukaryotes (c–I, l–r), most with moderate-to-high levels of taxonomic completeness (Fig. 2). The small sample artifact, represented by a terminal rate increase (TRI), is seen in all groups as a gradual increase or spike. It is likely caused by many published studies using an insufficient amount of gene sequence data to accurately estimate time (see text). A final sharp drop downwards in rate near zero time, the taxonomic artifact, is likely from omission of lineages younger than the chosen taxon, usually species (see text).

Four biases can affect the shape of rate curves near the present. First, the TRI has been studied extensively with empirical and simulated data and shown to arise from the small sample artifact (Hedges, et al. 2015; Marin, et al. 2016; Marin and Hedges 2018; Craig, et al. 2022). Young, short branches are expected to carry few substitutions, and small data sets often fail to capture them. Branch lengths and divergence times of young nodes are therefore underestimated, compressing those nodes toward the present and producing an artifactual rise in rate. This effect can extend back hundreds of millions of years and is visible in most major subclades of the TTOL (Fig. 7a–i). Second, the pull of the present (Nee, et al. 1994), an excess of young lineages in reconstructed trees because they have had less time to go extinct, could also produce a TRI in rate curves derived directly from lineage counts. Third, incomplete species sampling causes a downturn toward the present that may partly obscure a TRI (Craig, et al. 2022). Fourth, in some data sets (e.g., Fig. 7f–h) a final downturn in rate reflects the taxonomic artifact (Hedges, et al. 2015; Marin and Hedges 2018; Craig, et al. 2022): lineages younger than the chosen taxonomic level (e.g., species) are omitted by design. For trees that end in species, this resembles protracted speciation (Etienne and Rosindell 2012), in which the time required for species to form reduces apparent diversification rates near the present.

Several points help clarify the source of the TRI. Properly fitted birth–death models already account for the pull of the present (Nee, et al. 1994), so a fitted model would not infer a rate increase from that cause alone. The TRI is readily produced in simulations with limited sequence data, and it diminishes as data increase, both in simulations and in data-rich empirical timetrees (Marin and Hedges 2018; Craig, et al. 2022). If the pull of the present were the main cause, a TRI would persist as data increase. Because most published timetrees are currently data-poor (Craig, et al. 2022), the default explanation for a TRI in such trees should be the small sample artifact rather than the pull of the present. We therefore attribute the TRI in the TTOL to that artifact, while recognizing the complexities involved in interpreting species diversification rates.

An alternative interpretation is that the TRI is real and reflects a general time-dependency of evolutionary rates, in which younger clades show higher estimated rates (Henao Diaz, et al. 2019; Harmon, et al. 2021). In the Henao Diaz et al. (2019) study, 58 of the 104 timetrees analyzed were built from small numbers of genes (1–10), and many were taxonomically incomplete, a combination that Craig et al. (2022) showed can produce the TRI artifact. Other studies also question a biological explanation. Louca et al. (2022) attributed most of this age–rate scaling to sampling bias, because analyses favor unusually large clades. Statistical scaling also contributes because dividing a noisy measure of change by time and plotting it against time produces negative scaling even when rates are constant (the ratio artifact) (O’Meara and Beaulieu 2024; De Lisle and Svensson 2026). A reanalysis of the Henao Diaz et al. (2019) data found little support for a general time-dependency (De Lisle and Svensson 2026).

The ratio artifact and the small sample artifact are distinct but compatible. The ratio artifact comes from unbiased error in the amount of change. The small sample artifact is a directional underestimation of young node ages, demonstrated against known divergence times in simulations, and it diminishes as sequence data increase, which the ratio artifact does not predict. Where both act, they compound, because underestimated ages shrink the denominator of rates for the youngest clades. Tests that found little effect of divergence-time error on age–rate scaling modeled unbiased (Henao Diaz, et al. 2019) or source-specific (Louca, et al. 2022) errors, so they did not address this directional bias.

Finally, for any timetree of extant species, infinitely many histories of time-varying speciation and extinction rates have exactly the same likelihood (Louca and Pennell 2020). Only certain combined quantities, such as the pulled diversification rate, can be estimated reliably. Firm conclusions about the timing of rate changes from such analyses therefore require caution.

### A eukaryotic timescale of speciation

Timetrees provide a useful data source for measuring time-to-speciation (TTS). The earliest split within a species is the crown node, whereas the split separating that species from its closest relative (another species or group of species) is its stem node. The TTS of each species must fall within that interval, assuming that the taxonomy is correct. The average TTS for a group of species can be estimated from the mode of overlapped crown-stem time intervals. The mode is appropriate because the distribution is skewed towards stem time by extinction and incomplete sampling.

Hedges et al. (2015) validated this method in simulations and used it to estimate TTS for 339 species (199 vertebrates, 85 invertebrates, and 55 plants) with published population-level studies; *Materials and methods*). Speciation times among diverse groups of eukaryotes were approximately 2 million years (Myr) with confidence intervals spanning 1–4 Myr, without a strong or obvious relationship with body size, generation time, or life history. Based on these patterns, the buildup of genetic incompatibilities, the genetic mechanism for speciation (Bateson 1909; Orr 1995), was considered to provide the best explanation for why TTS is clock-like across diverse species (Hedges, et al. 2015).

Here, we analyzed a larger dataset of 709 eukaryote species (344 vertebrates, 126 invertebrates, and 249 plants) drawn directly from *TimeTree 6.* In the present analysis, crown times were obtained primarily from splits among subspecific taxa, and crown and stem times (nodes in *TimeTree*’s TTOL) represented consensus times from the literature. Despite differences in data assembly between Hedges et al. (2015) and the current analysis, the modes were similar, with TTS in eukaryotes overall averaging 2.2 Myr and the modes and CIs of vertebrates, invertebrates, and plants spanning 1–4 Myr (**Fig. 8**; Materials and methods; supplementary table S4). Although it is not possible to estimate TTS of individual species using this approach, 90% of stem ages were >1.0 Myr and 88% of crown ages were <4.0 Myr (supplementary table S4). Even more importantly, only 6 (0.8%) stem times were <200,000 years, illustrating the rarity of “young” species. As a cautionary note, TTS estimates may be affected by the same sampling artifact that causes TRI. Therefore, future estimates of TTS using larger sequence data sets could be older. Nonetheless, our new TTS estimates remain consistent with a genetic mechanism of speciation caused by the buildup of incompatibilities.

**Figure 8.**
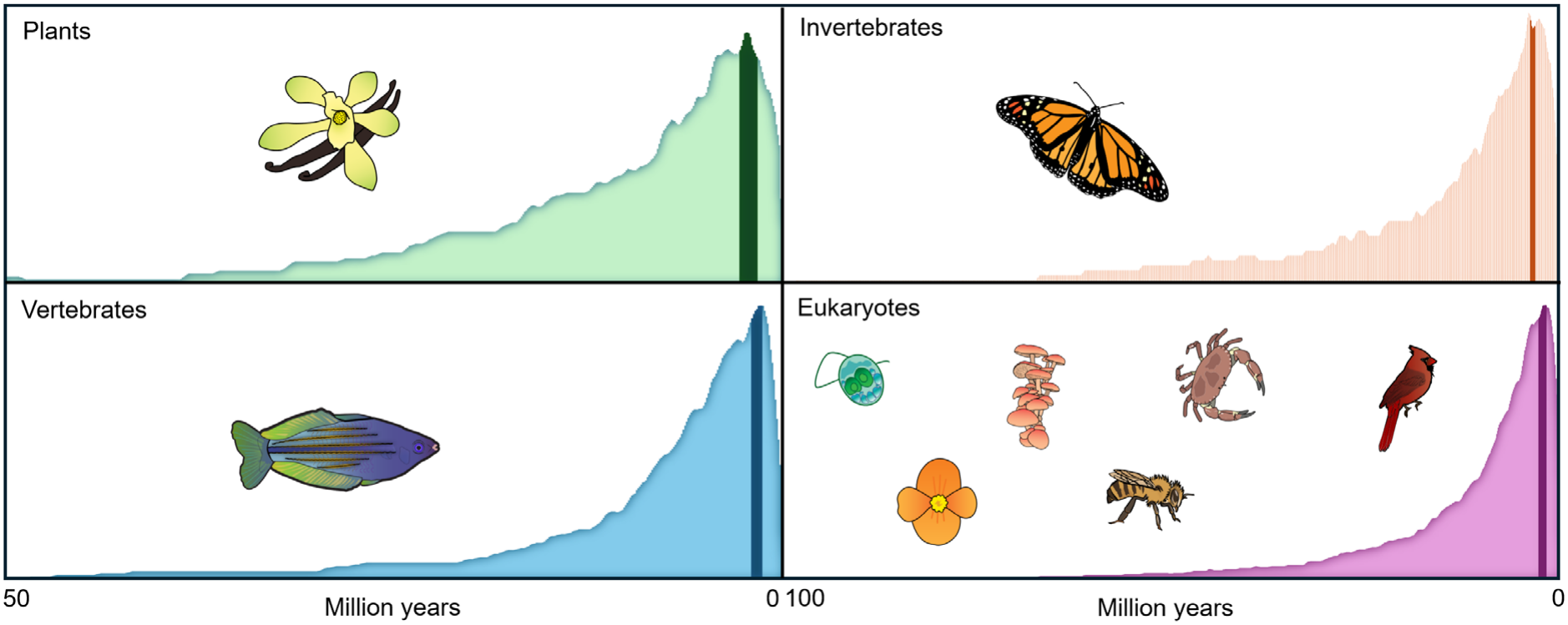
Time-to-speciation in eukaryotes. We used modes across intervals between crown time (earliest split within a species; e.g., among subspecies) and stem time (split with the closest relative of the species). Shown are plants (2.37 Myr, CI: 1.75–2.85 Myr 369 sp.), invertebrates (3.45 Myr, CI: 3.14–3.75 Myr, 139 sp.), vertebrates (1.73 Myr, CI: 1.49–2.15 Myr, 407 sp.), and all eukaryotes (2.2 Myr, CI: 1.91–2.89 Myr, 915 sp.).

While these TTS data are best explained by a genetic mechanism for speciation, a major assumption has been that ecological factors and organismal traits drive speciation (Schluter 2000; Nosil 2012; McGee, et al. 2020; Blaimer, et al. 2023). However, while natural selection might lead to reproductive isolation in the short term, speciation is a long-term process, as demonstrated with timetrees and TTS. This growing evidence for speciation being a clock-like and long-term process now questions reported cases of rapid species formation (e.g., tens to thousands of years).

Paleontologically, TTS has been difficult to estimate because it requires a fine-grained fossil record and measurable characters that are proxies for speciation, a combination almost impossible to find and leading to decades of debate (Gould and Eldredge 1993; Hunt, et al. 2025). One key prediction of a popular model of speciation, punctuated equilibrium, is that speciation is rapid, taking about 50,000 years (Eldredge and Gould 1972). However, in a recent review of evidence for the model (Hunt, et al. 2025), the “equilibrium” portion was supported but the “punctuation” portion, involving rapid speciation pulses, was found to be inconclusive. Therefore, the fossil record remains silent on this question.

However, there are published claims of rapid speciation among living species that challenge the model of long-term TTS based on timetrees. Notable examples include Darwin’s finches (Lamichhaney, et al. 2018; Grant and Grant 2025) and the massive radiations of East African cichlid fishes (Meier, et al. 2017; Irisarri, et al. 2018; Svardal, et al. 2020; Meier, et al. 2023). A common mechanism in these radiations is the utilization of standing genetic variation (polymorphisms) derived from ancient hybridization events, which effectively bypasses the long waiting period typically required for postzygotic reproductive isolation (Marques, et al. 2019). These polymorphisms enable rapid phenotypic and behavioral differentiation, allowing lineages to exploit distinct ecological niches. However, lacking robust post-zygotic isolation, these rapidly evolved lineages frequently interbreed with close relatives when spatial or behavioral barriers break down (Rometsch, et al. 2020).

Such instances of rapid speciation share striking parallels with discrete “morphs” observed in other animal taxa, including birds, butterflies, and lizards (Kunte, et al. 2014; Lamichhaney, et al. 2016; Corl, et al. 2026). In those systems, supergenes and chromosomal inversions maintain highly divergent morphologies and behaviors within a single interbreeding population. While East African cichlids exhibit this compartmentalization on a much larger, macroevolutionary scale, the underlying genetic architecture is conceptually similar. Consequently, an argument could be made that many of these “rapidly evolving species” function operationally as morphs within an interconnected network. If this hypothesis is confirmed, it would reinforce a common definition of species as independent, permanently isolated evolutionary branches on the tree of life, while recognizing ‘species morphs’ as dynamic, ecologically specialized genetic variants that may be evolutionarily short-lived.

## Conclusions

Because most living species are represented by accessible organic material in museums and herbaria, a more comprehensive global timetree of life is increasingly attainable. Continued expansion of that timetree will refine our understanding of biological history. However, even at only 8% of species completeness, this current synthesis reveals several persistent macroevolutionary patterns that can be taken as working hypotheses. These include a constant rate of expansion of species diversity and a time-to-speciation scale of approximately 1–4 Myr across diverse eukaryotes, supporting a genetic model of speciation. If these hypotheses are true, such global rate constancy and clock-like speciation challenge foundational paradigms in ecology and evolutionary biology, which traditionally hold that natural selection and key adaptations drive speciation events and major radiations.

Although phylogenies utilizing dense genomic alignments and complete taxonomic sampling have been scarce in the past, timetrees are becoming larger and more comprehensive, which will provide greater resolution of evolutionary timescales and more accurate rates and TTS in the future. Ultimately, if natural selection is largely uncoupled from speciation and diversification rates, these emerging clock-like patterns may redefine our understanding of the mechanisms shaping the tree of life. *TimeTree* provides a growing framework for studying such patterns while making evolutionary timescales and analytical tools accessible to researchers, educators, and the public.

## Materials and methods

### TTOL data collection

Only published timetrees are included. Our primary method was to obtain a Newick-formatted timetree associated with a study, either as a published supplementary file or from the author. If that method failed, we reconstructed the published timetree using a semi-automated process (Allard and Kumar 2026). Although timetrees are integrated into the database for general use in searches, users can also view and download timetrees from individual studies. *TimeTree* includes several extinct taxa that have been successfully sequenced and timed, such as neanderthals, but the vast majority of species in *TimeTree* are living.

### TTOL analytics and synthesis

The TTOL is constructed by incorporating topological relationships from source trees into the unresolved regions of a conservative taxonomic backbone, which provides a necessary organizational scaffold and a default topology. As in previous iterations, the backbone is the NCBI taxonomy (Schoch, et al. 2020) pruned to the complete set of source-tree taxa. Source trees may support taxon relationships that conflict with the backbone. To allow well-supported alternatives to be evaluated during tree construction, conflicting backbone regions were dissolved only where multiple independent source trees were concordant in their disagreement with the backbone.

For each focal NCBI taxon, we evaluated monophyly by comparing its direct descendants with the descendants of its sibling taxa, after bypassing any unclassified or otherwise ignored intervening taxa. A source tree was informative when it contained at least two ingroup taxa and one comparison taxon. The focal taxon was classified as non-monophyletic when the clade defined by the most recent common ancestor of all sampled ingroup taxa also contained a comparison taxon. Constraint relaxation was only considered for nodes with at least five informative source trees, of which at least 80% exhibit non-monophyly for the target group. Furthermore, if the source trees contain multiple nonmonophyletic topologies, the constraint can only be relaxed if a consensus alternative topology is present in at least five trees and at least 80% of the total informative trees. Taxa from *incertae sedis* and unclassified groups were permitted to move within their base clade.

We introduced refinements into our process to improve the concordance between TTOL and source trees. We began by resolving a clade of interest so that the topology was maximally compatible with all relevant subtrees, to prevent later steps from introducing resolutions not found in source trees. This had three possible outcomes: 1) the clade resolved fully, 2) no resolutions were made, or 3) a loose collection of partially resolved clusters and taxa of indeterminate placement. In scenarios 2 and 3, we passed the incompletely resolved clades to a modified version of the hierarchical average linkage approach, originally described in Hedges et al. (2015), augmented to evaluate placement of loose taxa within existing clusters.

Once a clade of interest is fully resolved, we tested resolutions locally and iteratively rearranged them to maximize concordance with the topology most supported by source subtrees. In *TimeTree 6*, this process is restricted from altering topological constraints introduced by the NCBI backbone. Once a clade of interest is fully resolved, we tested resolutions locally and iteratively rearranged them to maximize concordance with the topology most supported by source subtrees. In *TimeTree 6*, this process is restricted from altering topological constraints introduced by the NCBI backbone. Remaining undated nodes were assigned interpolated dates. For each path consisting of one or more consecutive undated nodes, their dates were assigned by linear interpolation bounded by their nearest data-backed ancestor and first data-backed descendant or tip. Where an undated node had multiple descendant paths, the oldest suggested age was retained. For example, two consecutive undated nodes between ancestors and descendants dated at 100 and 40 Ma would receive ages of 80 and 60 Ma, respectively. Cases in which descendants were older than ancestors contributed to interpolated ages that were likewise older than ancestors but were retained for the subsequent least-squares smoothing step.

Node ages were adjusted by an iterative weighted least-squares procedure, working from descendants toward ancestors. When a descendant was older than its ancestor, the nodes were combined into a group and assigned a shared age calculated as the weighted average of their starting ages. The group was then checked against neighboring nodes or groups and expanded whenever their age ordering remained inconsistent. When several descendant groups required adjustment, the oldest adjacent descendant group was included first. The shared age was recalculated after each addition, retaining the original starting ages and weights of all included nodes. This process continued until every ancestor was at least as old as its descendants. Study-supported nodes received weights of 1 + n^0.8^, capped at 10, where n is the number of contributing studies; interpolated nodes received weights of 0.2. Interpolated and smoothed times are denoted on the TimeTree website as “adjusted time.”

### Updates to divergence estimate summary

We now aggregate divergence times across studies using the Huber M-estimator of location (Huber 1964, 1967) with the conventional tuning constant equal to 1.345. Confidence intervals were calculated using the large-sample sandwich variance estimator for M-estimators. Published divergence time estimates are treated as distinct scientific inferences derived from a variety of analytical factors, including molecular datasets, calibration strategies, clock models, and taxon sampling. Estimates that differ substantially from the remainder of the literature are not uncommon and may nevertheless provide meaningful evidence regarding the underlying divergence. Arithmetic means are highly sensitive to such observations, whereas medians discard significant quantitative information. In contrast, the Huber M-estimator retains contributions from all curated estimates while limiting the influence of highly discordant estimates.

### Analysis of divergence time stability

Published estimates were assigned to five non-cumulative 5-year intervals spanning 2000–2025: 2000–2004, 2005–2009, 2010–2014, 2015–2019, 2020–2025 (for completeness, some studies in 2025 were added). Nodes represented by one or more estimates in at least four intervals were retained. Ages were normalized within nodes to permit comparison of proportional changes across divergences of different absolute ages. This was accomplished by normalizing them to the node-specific *TimeTree* reference value (the Huber estimator displayed by *TimeTree*) used in the analysis. The uncertainty estimates do not account for the sharing of sequence data sets and calibrations among some studies. Analyses identified nodes showing a consistent monotonic trend across all five intervals. We used Page’s L test to look for a trend in the mean of each bin, along with Adjacent-bin Wilcoxon tests to identify the significant shifts.

### Analysis of Linnean Ranks

For this analysis, we compared the modal crown times of different Linnaean groups. For species, we used the stem time because *TimeTree* has limited information on population divergences. The data are listed in supplementary table S3. The half-range mode and its CI were estimated (Hedges and Shah 2003).

### Exposure-weighted branching rates through time

We quantified temporal variation in diversification rates from the phylogeny using an exposure-weighted sliding-window estimator. For an interval *I*, the numerator was the number of internal branching events and the denominator was the sum lineage-time exposed to branching. Rates therefore describe observed branching events per time, normalized by extant lineages. Importantly, this is conceptually, but not methodologically, equivalent to existing methods which estimate rates of speciation, extinction, and net diversification by fitting a birth-death model. These model-based approaches are infeasible given the scale of the TTOL phylogeny, necessitating the development of a direct analytical approach. Therefore, we use the term “diversification rate” hereafter as a proxy for the exposure-weighted branching rate, which is calculated as follows.

Let *L(t)* denote the number of reconstructed lineages present at time *t* before the present. For interval *I* = [*t1, t2*], total lineage-time exposure was calculated as

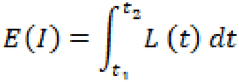

equivalent to summing all branch segments that overlap *I* for a given interval.

### Event-based sliding windows and temporal placement

Internal-node ages were ordered from the present toward the root. Regular windows targeted 100 branching events and advanced in steps of 10 events, in a sliding-window scheme. Events tied at either boundary were retained together, so realized counts could exceed the target rather than arbitrarily splitting simultaneous events. For each window *w*, the rate was estimated as

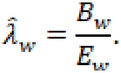

Where *B_w_* is the number of observed internal branching events within window *w* and *E_w_* is the total lineage-time exposure within that window. Each regular-window estimate was plotted at the temporal midpoint of the interval it summarized,

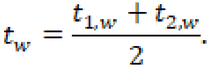

Windows shorter than 0.1 time units were excluded to limit unstable estimates caused by tied ages, polytomies, or very short internal branches.

### Parametric event-count bootstrap and figure presentation

Uncertainty was visualized with a parametric event-count bootstrap conditional on the observed tree, window boundaries, and lineage exposures. For every valid regular window and the crown-anchored bin when present, the expected count was defined by the observed rate and exposure:

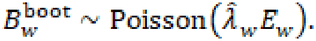

For each of 1,000 replicates, an event count was drawn independently for every window from this Poisson distribution and divided by the unchanged exposure denominator:

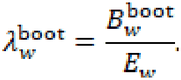

### Analysis of Time-to-Speciation

For this analysis, we followed the earlier method of assembling intervals of crown and stem times and calculating modes of 1 my bins (Hedges, et al. 2015). Crown times represented the earliest node time within a species and stem time was the node time of that species to its closest relative. We analyzed 709 eukaryote species (344 vertebrates, 126 invertebrates, and 249 plants) from *TimeTree 6,* with crown times mostly from splits among subspecific taxa. The method of using the mode of crown and stem ages was demonstrated to be robust in simulations (Hedges, et al. 2015) that addressed undersampling (accomplished by increasing the probability of sampling older species nodes and younger population nodes) and noise (accomplished by adding species intervals that did not include the TTS).

## Supplementary Material

Supplementary tables S1–S4 are available at *Molecular Biology and Evolution* online (http://www.mbe.oxfordjournals.org/).

## Data and code availability

*TimeTree 6*, including study data and biodiversity metrics, is publicly available at https://timetree.org/. Programmatic access is provided at https://timetree.temple.edu/api.

## Acknowledgments

The development of *TimeTree 6* has been supported by a DBI grant (2318917) from the United States National Science Foundation (to S.B.H. and S.K). We also thank that agency and others for prior funding of *TimeTree* since its genesis. We thank the many people who have assisted over the years with *TimeTree*, including most recently Caryn Babaian, Whitney L. Fischer, Shelly Gupta, Zoran Obradovic, Maxwell Sanderford, Brandon Son, and Glen Stecher. For creating *TimeTree* silhouettes and illustrations used here we thank Brooke A. Gattens, Amanda Hippenstiel, Audrie Z. Kapinus, Lainey M. Lee, Jaclyn McKay, Anastasia Nikolaeva, Molly J. Oberholtzer, and Lindsay A. Stork. Finally, we thank the many scientists who have contributed their published timetrees and users who have provided feedback.

